# Differential Bayesian analysis of genomic sequences identifies *M. tuberculosis* genes under positive selection in TB patients with diabetes

**DOI:** 10.64898/2026.12.06.771756

**Authors:** Harsh Dave, Anthony Shatby, Max Smith, Thomas Ioerger

## Abstract

Diabetes has long been recognized as a risk factor for tuberculosis, treatment failure, and even relapse. Analysis of mutational patterns in the *M. tuberculosis* genome in clinical isolates from tuberculosis (TB) patients with diabetes can reveal how the bacteria respond to unique stresses in such hosts. In this paper, we use Differential Bayesian analysis to identify just such genes, comparing whole-genome sequences from 922 clinical isolates, 178 from TB patients with diabetes and 744 from patients without. We used a Bayesian method, GenomegaMap, to estimate the posterior distribution of omega (dN/dS) for each gene in each cohort. The genes were then ranked by the difference of those posterior distributions (DPD), which was used to identify genes where omega is significantly higher in the diabetes cohort than in the matched non-diabetes cohort. We show that the DPD results are consistent with ranking from two other previously established methods for detecting positive selection, pN/pS calculation and phylogenetic maximum-likelihood estimation with PAML, once each method is adapted for pairwise comparison between two populations. Among the genes under positive (or negative selection) specifically in diabetic patients, we find multiple genes associated with response to oxidative stress and cell-wall modification.

## Introduction

While tuberculosis (TB) remains one of the most prevalent infectious diseases worldwide, the disease is especially problematic for cohorts with certain comorbidities, including diabetes. Diabetes is a growing epidemic worldwide (currently estimated at around 589 million people (1)), though it is often undiagnosed and/or untreated (2). Diabetes (specifically, type 2 diabetes mellitus, DM) has long been recognized as a risk factor for TB (3, 4). Multiple epidemiological studies have confirmed an association between TB and diabetes, concluding that the risk of developing TB is roughly 2- to 3-fold higher in patients with DM than in those without (5–7). Baker (8) showed that TB risk increases with the number of diabetes complications. As a result, roughly 12–15% of TB patients have diabetes (TBDM) (9, 10). Whether diabetes is associated with drug-resistant TB (DR-TB) is unclear because studies have reported conflicting findings, some concluding for association (11–14) and some against (15–18).

TB in patients with diabetes has been suggested to lead to more severe disease and worse outcomes. Baker (15) found a 1.69-fold increase in the risk of treatment failure or death among TB patients with diabetes. Treatment failure was defined as sputum smear or culture positivity at five months or later. TB patients with diabetes have a lower smear-negative rate at the end of treatment compared to TB patients without diabetes (19, 20). This could be attributable to a delay in sputum conversion in TBDM patients (21). Patients with TBDM often exhibit higher levels of tissue damage due to increased inflammation (22). TBDM patients also develop more cavitary disease, which leads to higher bacterial burdens and suggests this cohort might be more infectious (14, 21). Baker (15) found that the risk of death from any cause was 4.95-fold higher in TBDM patients when adjusted for age and other factors. In a study in Tanzania, death during TB treatment was five times as likely among patients with diabetes as among those without (23). There is evidence that diabetes increases the risk for TB relapse as well (4-6-fold) (15, 21, 24).

The mechanistic reasons for the increased association between TB and diabetes are still unclear. One hypothesis involves perturbation of the innate immune response in patients with DM (25). One study found a general hyperinflammatory response in peripheral blood, which elevated T-cell responses and production of cytokines (26). However, other studies have found increased levels of anti-inflammatory cytokines such as IL-10 (27). Furthermore, monocytes exposed to serum from patients with diabetes showed reduced binding and phagocytosis of TB bacilli (28), which could help explain the delayed onset of adaptive immunity in patients with diabetes (29).

Diabetes could have other effects on TB infection related to metabolic differences, including an increased oxidative environment in patients with diabetes, possibly linked to transient episodes of hyperglycemia (30), and in generating ROS (reactive oxygen species) as a side effect of elevated oxygen consumption during glycolysis. Thus, pressures due to oxidative stress could be exacerbated in TBDM patients (31). Treatment with the anti-diabetic drug metformin, which reduces ROS by inhibiting the activity of the electron transport chain in mitochondria, has been shown to reduce bacterial burden, enhance anti-TB drug efficacy, and reduce tissue damage due to inflammation in animal models of infection, and reduce lung cavitation and mortality in TBDM patients (32, 33). Supporting the hypothesis that *M. tuberculosis (Mtb)* bacilli experience an increased oxidative environment in patients with DM, Mave (34) found evidence for increased oxidative DNA damage in *Mtb* isolates from TBDM patients in India through genome sequencing and analysis of mutations acquired in-host during infection, observing a higher mutation rate in patients with DM than in those without.

Whole-genome sequencing (WGS) data are available for many clinical isolates of *Mtb*, and analysis of genetic variants can help reveal genes in the *Mtb* genome that might play an adaptive role in response to specific stresses in patients with diabetes. Evidence of positive selection can reveal adaptation to pressures through the local accumulation of excess non-synonymous (NS) mutations, relative to the synonymous (S) substitution rate, especially among recent, unfixed mutations. Such mutations could provide a fitness advantage during infection in the face of modern clinical stresses (especially drug treatment (35–37), diet, comorbidities, compromised immune status, etc.). To gain insight into the interaction between TB and diabetes, we used a Bayesian model of molecular sequence evolution in GenomegaMap (38) to calculate the posterior probability distribution of dN/dS (the omega parameter) for each gene using genome sequences from a cohort of TBDM patients. Importantly, to distinguish candidate *Mtb* genes specifically associated with diabetes from other genes that are generally under positive selection in *Mtb* clinical populations, we selected a comparison cohort of TB patients *without* diabetes with a similar geographic distribution and distribution of lineages (sampled from the same genome sequencing projects). Differential Bayesian analysis utilizes the posterior distributions (from MCMC sampling) of omega to determine the confidence in differences in point-estimates (means) of omega and thus can support rigorous testing of significance of differences between cohorts for each gene. We refer to this as the DPD method (Difference of Posterior Distributions). We show that the ranking of genes by DPD is consistent with two alternative computational methods for evaluating selection – calculation of pN/pS, and maximum likelihood estimation of omega (using PAML) – once each method is suitably adapted for comparative analysis between two populations; the methods show agreement in their results. Using the DPD method, we identify a set of candidate genes in the *Mtb* genome with statistically significant evidence of increased positive selection in the diabetes cohort compared to the non-diabetes cohort, suggesting they might play an adaptive role in TB infection or survival specifically in patients with diabetes. Among the most highly ranked genes, we find multiple genes associated with response to oxidative stress and cell-wall modification.

## Methods and materials

### Assembly of whole-genome sequencing datasets

Whole-genome sequencing datasets for *M. tuberculosis* clinical isolates were obtained from the TANDEM (9) and MEX-TB (39) studies via the NCBI Sequence Read Archive (SRA, downloaded 05/16/2025; subjects were identified only by SRA dataset accession numbers), using isolates for which diabetes status was explicitly reported in the metadata. Non-diabetes isolates were drawn from the same two studies. Genomes were reassembled from FASTQ files using Pilon (40) and characterized with TB-Profiler (41) for lineage and drug-resistance markers. Isolates were then excluded on two quality filters: a median sequencing depth below 40 across the target regions, and classification by TB-Profiler as a mixed isolate (with markers representing more than one sub-lineage). Of the 982 isolates retrieved, 178 diabetes (DB) and 744 non-diabetes (NDB) isolates passed the quality filters, leaving 922 isolates in total. Isolate accession numbers and metadata are provided in Supplemental Datafile S1.

For each isolate and each gene, the coding sequence was extracted from that isolate’s Pilon assembly and written into aligned FASTA files for all 4,018 annotated ORFs in the H37Rv genome (NC_000962.3). Any codon containing a gap character, an ambiguous nucleotide (marked ‘Amb’ based on Pilon criteria for base call quality), or a stop codon was replaced with “---”, so that the codon was treated as missing data rather than as a substitution.

### GenomegaMap

The alignment file for each gene was divided into cohorts (DB, NDB, DR, DS, or all isolates combined) and run through GenomegaMap accordingly (v1.0.1, https://github.com/danny-wilson/genomegaMap) using the Constant (gene-level) model to calculate posterior distributions for omega using MCMC sampling. GenomegaMap models codon diversity under the NY98 codon substitution model (42), in which a nonsynonymous substitution occurs at ω times the rate of its synonymous counterpart, and samples the posterior by Metropolis-Hastings with log-uniform proposal distributions on ω, κ and θ (38). For prior distributions, default parameters distributed with the software were used: improper log-uniform priors on the diversity parameter θ and the transition/transversion ratio κ, and an exponential prior with mean 1 on ω (equivalently, a gamma prior with shape 1 and scale 1). Equilibrium codon frequencies were fixed uniform at 1/61 per codon.

Each gene was run for 10,000 MCMC iterations per cohort. The first 2,000 samples were discarded as burn-in, and every fifth iteration after that was kept, giving 1,600 posterior samples of ω.

Each posterior was summarized by its mean and by a 95% credible interval taken as the 2.5th and 97.5th percentiles of those samples. For statistical significance, a gene was judged to be under significant positive selection when the lower bound of its 95% credible interval for ω exceeded 1.

### DPD Calculation

To identify genes under positive selection specifically in the diabetes cohort, we compared the two cohorts’ posteriors against each other (DB vs NDB). The cohorts were independently analyzed by GenomegaMap, and we quantified their difference as the probability that a random draw from the DB distribution would exceed a random draw from the NDB distribution. We call this quantity DPD, for difference of posterior distributions:

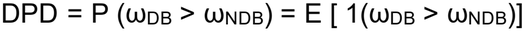

where ω_DB_ and ω_NDB_ are independent draws from the diabetes and non-diabetes posteriors, E[] is expectation, and 1(·) is the indicator function, which takes the value 1 when the condition inside it holds and 0 otherwise. DPD was estimated from 10,000 such draws per gene. A DPD near 1 means ω is higher in diabetes in nearly every draw, a DPD near 0 means it is higher in non-diabetes, and 0.5 means the two posteriors are overlapping and indistinguishable. A DPD above 0.95 is equivalent to requiring the 95% credible interval of the difference ω_DB_ − ω_NDB_ to lie entirely above 0.

### pN/pS Analysis

We tabulated NS and S mutation counts for each gene in each cohort against the H37Rv reference sequence (excluding gaps and ambiguous nucleotides, as above). At each codon position, the reference codon’s nine single-nucleotide substitutions are classified as synonymous or nonsynonymous to give the total number of possible changes of each type. Each distinct non-reference codon was counted once for a given group of isolates, regardless of how many of the isolates carried that same mutation. pN and pS are the observed counts divided by the corresponding possible counts (including pseudocounts of 1 in the numerator and denominator, due to the sparsity of mutations in the sequence data). Codons with multiple nucleotide changes are handled by averaging over all possible paths of conversion by single mutations in any order (43). Our pNpS.py script for doing this calculation is provided in the Github repository. (See comparison to MEGA in Supplemental Material.)

To compare pN/pS for a gene between two cohorts (diabetes versus non-diabetes), we took the difference of log₂(pN/pS) instead of the raw difference, since the range of pN/pS is compressed between 0 and 1 for negative selection and is unbounded above 1 for positive selection:

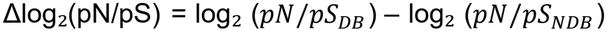

The statistical significance of differences in pN/pS between cohorts was assessed with a χ^2^ test on the four counts (Pearson 2 × 2 contingency table), arranged as [[DB NS, DB S], [NDB NS, NDB S]]. (Supplemental Material, “Ranking by Δlog2(pN/pS), DPD, and χ2”.) When any of the four cells was zero, we added a pseudo count of 1 to all four cells to calculate the χ^2^ value. The χ^2^ value was used to determine a p-value based on 1 degree of freedom.

### PAML

Maximum likelihood evaluation of dN/dS for each gene was computed with *codeml* from the PAML package (44). A single phylogeny of all 922 isolates was generated from 51,778 SNPs in coding regions (excluding those in PPE, PE_PGRS, and known drug-resistance genes; using only confident base calls that pass the quality filters in Pilon) by maximum parsimony using TNT (45). The branch model in PAML requires each cohort to form its own clade, and in the full phylogeny the two cohorts (DB and NDB isolates) are interleaved throughout, so the cohorts were separated into distinct subtrees and rejoined with a branch at the root (using branch labels $1 and $2). The subtrees were pruned (independently) to remove taxa with identical haplotypes. *codeml* re-estimates branch lengths internally.

ω was estimated with uniform codon frequencies (CodonFreq = 0), the transition/transversion ratio fixed (fix_kappa = 1, κ = 4), a single ω category per branch class (NSsites = 0), and no molecular clock (clock = 0). A difference in selective pressure between the cohorts was tested by a likelihood-ratio test (LRT) of the one-ratio model (M0, a single ω shared by both clades) against the two-ratio branch model (M2, a separate ω for the DB and the NDB clade) (46), with one degree of freedom; the difference in log-likelihoods is 2ΔLL = 2(lnL_M2_ − lnL_M0_). Since high 2ΔLL values can reflect differences in either direction, we report the signed statistic, sign (ω_DB_ − ω_NDB_) × 2ΔLL, which is positive when ω is higher in the diabetes cohort.

Not every gene in the TB genome could be evaluated this way using PAML. ω is a ratio of nonsynonymous to synonymous rates, so a cohort with no synonymous changes or no non-synonymous changes gives a meaningless result (999 or 0.0001). Such genes are not testable. Per-gene results, and the reason for every exclusion, are given in Supplemental Datafile S2 and in Supplemental Material (“Testing Genes with PAML”).

### Code availability

Scripts are available in a public GitHub repository (https://github.com/ioerger/TB_diabetes_positive_selection). The repository contains collapse_isolates.py, which reduces each gene’s sequences to unique haplotypes and prunes the tree accordingly, as well as pNpS.py, which counts NS and S changes relative to reference sequences in H37Rv and computes pN/pS.

## Results

### Sources of *M. tuberculosis* clinical isolates from TB patients with and without diabetes

We assembled a collection of 922 *M. tuberculosis* clinical isolates from patients with and without diabetes for which whole-genome sequencing data were available. From the NCBI Sequence Read Archive (SRA), we obtained isolates from the TANDEM study (9), primarily from patients in Peru and Indonesia, and the Mex-TB study (39), with isolates from Mexico. This collection comprises 178 isolates from TB patients with diabetes and 744 from patients without. In both studies, the presence of diabetes was determined based on clinical assessments, such as HbA1c, and was specific to type 2 diabetes mellitus. Although lack of annotation regarding diabetes status is common for most *Mtb* sequencing datasets in SRA and cannot usually be interpreted as ‘non-diabetes’ (absence merely indicates a lack of information), the non-diabetes isolates from these studies were explicitly categorized as non-diabetes based on clinical assessments. The combined dataset analyzed consisted of 922 *Mtb* clinical isolates, of which 19% were from TBDM patients. The list of isolates and associated metadata used in this analysis is provided in Supplemental Datafile S1.

The genomes were reassembled from raw sequencing reads using Pilon (40) and analyzed using TB-Profiler (41) (see details and quality filters described in Methods). Of the 982 isolates retrieved from SRA, 922 passed these filters. Table 1 reports basic statistics for this collection of isolates. Most of the isolates belonged to *Mtb* lineages L2 (20.7%) and L4 (75.9%). When divided into diabetes (DB) and non-diabetes (NDB) subsets, lineage proportions were similar, and there was no statistically significant association of diabetes with lineage (χ^2^ = 4.53, df = 2, P-value = 0.10). Using genotypic drug-resistance markers, the overall proportion of resistance (to any of 18 first- and second-line drugs) was low at 22.2%. Again, the proportions of DR isolates were similar in the DB and NDB subsets. We tested for enrichment of drug resistance but did not find drug-resistant (DR) isolates to be associated with diabetes in this cohort (χ^2^ = 3.58, df = 1, P-value > 0.05). Bar charts of the proportions by country, lineage, and drug-resistance status are presented in Supplemental Figure S1. This collection of clinical isolates carries sufficient sequence variation to estimate ω for almost every gene in the genome, with a median of 11 distinct alleles per gene and only 28 of 3,888 genes (all genes except PPE and PE_PGRS) containing no alleles at all (Supplemental Figure S2; Supplemental Material, “Extent of sequence variation per gene”).

**Table 1.** Composition of Mtb clinical isolates used in this study (2 cohorts: with and without diabetes, including geographic distribution, MTBC lineage, and drug resistance (based on genotypic markers).

| **Group** | **Category** | **Overall (combined)** | **Diabetes (DB)** | **Non-diabetes (NDB)** |
|---|---|---|---|---|
| Total isolates |  | 922 | 178 | 744 |
| Source of isolates | TANDEM (Peru, Indonesia) | 847 (91.9%) | 150 (84.3%) | 697 (93.7%) |
|  | MEX-TB (Mexico) | 75 (8.1%) | 28 (15.7%) | 47 (6.3%) |
| Geographic origin | Peru | 479 (52.0%) | 42 (23.6%) | 437 (58.7%) |
|  | Indonesia | 368 (39.9%) | 108 (60.7%) | 260 (34.9%) |
|  | Mexico | 75 (8.1%) | 28 (15.7%) | 47 (6.3%) |
| MTBC lineage | Lineage 2 (Beijing) | 191 (20.7%) | 47 (26.4%) | 144 (19.4%) |
|  | Lineage 4 (Euro-American) | 700 (75.9%) | 125 (70.2%) | 575 (77.3%) |
|  | Other lineage | 31 (3.4%) | 6 (3.4%) | 25 (3.4%) |
| Drug resistance | Resistant* (non-sensitive) | 205 (22.2%) | 49 (27.5%) | 156 (21.0%) |
|  | Sensitive | 717 (77.8%) | 129 (72.5%) | 588 (79.0%) |

*\*Resistant (non-sensitive) was defined as genotypic drug resistance to any of 18 first or second line drugs, identified by TB-Profiler.*

### Bayesian analysis of genes with positive selection specifically in TB patients with diabetes

To identify genes that could play a role in adaptation (increased fitness or survival) in TBDM patients, we used a Bayesian method called GenomegaMap (38) to compute the relative rates of non-synonymous and synonymous mutations (the ‘ω’ or dN/dS parameter) in various subsets of isolates (cohorts), and then compared them. We first used GenomegaMap to calculate posterior distributions of omega for each gene in the TBDM cohort alone, finding 4 genes under positive selection (with the lower bound of the 95% credible interval > 1). The small number of significant genes is partly due to the small number of TBDM isolates (178). When run on the whole set of 922 isolates (DB and NDB), 13 genes were found under positive selection (Supplemental Datafile S3). However, many of these genes might be under positive selection not just in patients with diabetes, but also in more general collections of TB clinical isolates (i.e. not specific to diabetes).

To enhance specificity, we also ran GenomegaMap on the non-diabetes (NDB) cohort (744 isolates) and used a comparison of the posterior distributions of ω to identify genes that were specifically under positive selection in the diabetes (but not the non-diabetes) cohort. We computed the expected value of the difference in posterior distributions from MCMC sampling, which we call DPD (see Methods), and we treat genes with DPD > 0.95 as significant. A DPD above 0.95 is equivalent to requiring the 95% credible interval of the difference ω_DB_ − ω_NDB_ to lie entirely above 0. Using this criterion, we identified 35 genes with significant DPD scores. Of these, 18 had a posterior mean ω_DB_ > 1 and at least 15 distinct alleles across the 922 pooled isolates; they are shown in Table 2 and highlighted in Figure 1. Whereas several genes related to drug resistance (such as *pncA* and *gid*) were observed to be under positive selection in the whole collection of isolates (Supplemental Datafile S3), the list of genes under positive selection specifically in TB patients with diabetes (TBDM) was not related to drug resistance (Table 2). For comparison, we separately divided the isolates into drug-resistant (DR) and drug-sensitive (DS) groups (based on genotypic markers) and reran GenomegaMap, and multiple drug resistance genes (including *rpoB* and *pncA*) were found to be under positive selection, as expected (see Supplemental Datafile S4).

**Figure 1.**
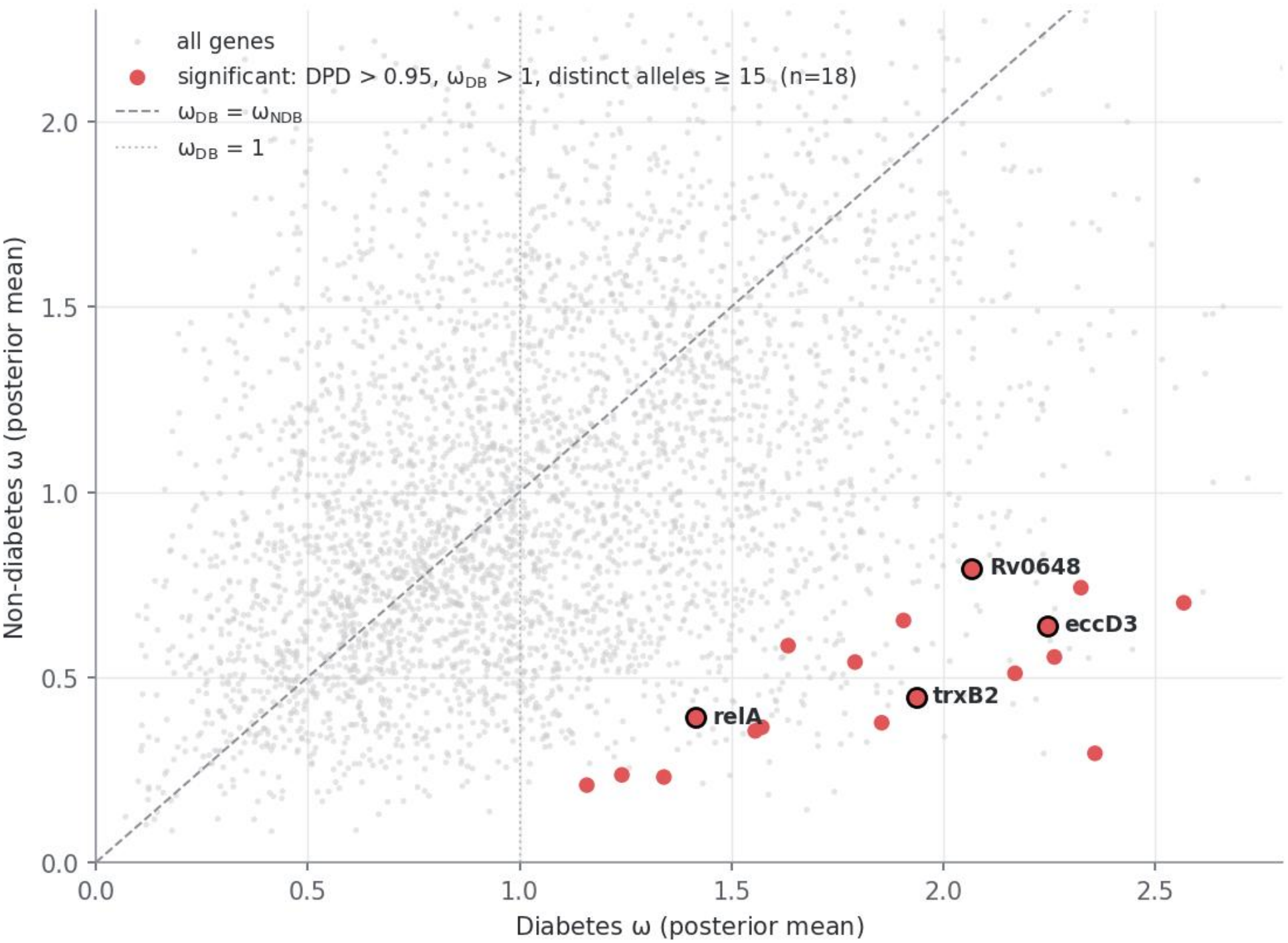
Posterior mean ω for all 4,018 genes in diabetes on the x axis against non-diabetes on the y axis. Grey points are all genes, and red points are the 18 genes under significant positive selection in diabetes; the four discussed in the text are labeled: *eccD3*, *relA*, *trxB2* and Rv0648. The dashed diagonal is where the two cohorts have equal ω, so genes below it are under more positive selection in diabetes than in non-diabetes, and the dotted vertical marks ω_DB_ = 1, the neutral selection threshold.

**Table 2.** Candidate genes under positive selection in diabetes (DPD method, comparing DB vs NDB cohorts). Criteria: DPD > 0.95, ω_DB_ > 1, with at least 15 distinct alleles (among 922 isolates pooled). DPD rank is the genome-wide rank out of 4018 genes.

| **DPD rank** | **Gene ID** | **Name** | **DPD P(ω<sub>DB</sub> > ω<sub>NDB</sub>)** | **DB ω (95% CI)** | **NDB ω (95% CI)** | **Distinct alleles** | **Function / annotation** |
|---|---|---|---|---|---|---|---|
| 2 | Rv2650c | - | 0.9897 | 1.57 (0.51-3.57) | 0.37 (0.18-0.65) | 46 | Possible PhiRv2 prophage protein |
| 3 | Rv2350c | *plcB* | 0.9872 | 2.36 (0.53-5.42) | 0.29 (0.13-0.55) | 38 | Membrane-associated phospholipase C 2 PlcB |
| 5 | Rv3193c | - | 0.9812 | 1.63 (0.74-3.03) | 0.59 (0.29-1.02) | 47 | Probable conserved transmembrane protein |
| 9 | Rv2812 | - | 0.9759 | 1.56 (0.44-3.51) | 0.36 (0.11-0.85) | 20 | Probable transposase |
| 10 | Rv0855 | *far* | 0.9723 | 1.16 (0.25-2.85) | 0.21 (0.05-0.56) | 15 | Probable fatty-acid-CoA racemase Far |
| 11 | Rv3913 | *trxB2* | 0.9719 | 1.94 (0.57-4.96) | 0.45 (0.13-1.01) | 15 | Probable thioredoxin reductase TrxB2 (TRXR) (TR) |
| 12 | Rv2583c | *relA* | 0.9702 | 1.41 (0.47-3.35) | 0.39 (0.14-0.84) | 29 | Probable GTP pyrophosphokinase RelA |
| 16 | Rv3635 | - | 0.9694 | 1.24 (0.26-3.27) | 0.24 (0.07-0.55) | 17 | Probable conserved transmembrane protein |
| 17 | Rv0290 | *eccD3* | 0.9684 | 2.24 (0.76-5.09) | 0.64 (0.23-1.40) | 23 | ESX conserved component EccA3 ESX-3 type VII secretion system protein |
| 19 | Rv0648 | - | 0.9662 | 2.07 (0.88-4.69) | 0.79 (0.41-1.42) | 55 | Alpha-mannosidase |
| 21 | Rv0373c | - | 0.9652 | 1.91 (0.70-3.83) | 0.65 (0.29-1.16) | 45 | Probable carbon monoxyde dehydrogenase (large chain) |
| 23 | Rv3377c | - | 0.9651 | 2.32 (0.83-5.32) | 0.74 (0.31-1.47) | 30 | Halimadienyl diphosphate synthase |
| 24 | Rv1496 | - | 0.9641 | 1.34 (0.24-3.87) | 0.23 (0.05-0.61) | 17 | Possible transport system kinase |
| 25 | Rv2813 | - | 0.9622 | 2.17 (0.57-5.48) | 0.51 (0.13-1.34) | 15 | hypothetical protein |
| 26 | Rv3740c | - | 0.9617 | 2.57 (0.73-5.96) | 0.70 (0.21-1.58) | 19 | Possible triacylglycerol synthase (diacylglycerol acyltransferase) |
| 29 | Rv0205 | - | 0.9599 | 2.26 (0.59-5.71) | 0.55 (0.16-1.39) | 16 | Probable conserved transmembrane protein |
| 31 | Rv0271c | *fadE6* | 0.9585 | 1.85 (0.34-4.97) | 0.38 (0.13-0.77) | 20 | Probable acyl-CoA dehydrogenase FadE6 |
| 32 | Rv2922c | *smc* | 0.9557 | 1.79 (0.52-4.42) | 0.54 (0.23-1.18) | 36 | Probable chromosome partition protein Smc |

Among the genes specifically under positive selection in TBDM patients are *eccD3*, *relA*, *trxB2*, and Rv0648, all of which were supported by at least 15 alleles (across all isolates). RelA is involved in triggering the stringent response under nutrient starvation (47); Rv0648 is a glycosylhydrolase (alpha-mannosidase) that modifies cell-wall polysaccharides (LAM, lipoarabinomannan) (48); TrxB2 is a thioredoxin reductase involved in maintaining the intracellular redox balance (49); and EccD3 is a component of the ESX-3 type VII secretion complex (50), which has been implicated in iron uptake (51). The functional roles these genes could play in adaptation to the unique stresses encountered in patients with diabetes are further elaborated in the Discussion below. These genes (in Table 2) have not generally been reported to be under positive selection in other studies (which have focused on general collections of *Mtb* clinical isolates, not specific to diabetes) (38, 52–56)(see Supplemental Datafile S5 for a summary).

The significance of these genes based on the Bayesian DPD test can be illustrated by comparing their posterior distributions for ω (as kernel densities over the MCMC samples), shown in Figure 2. For each of these four genes, it is evident that the posterior distribution of ω values from the diabetes samples is shifted toward higher values than the distribution from the non-diabetes samples, with minimal overlap of their tails.

**Figure 2.**
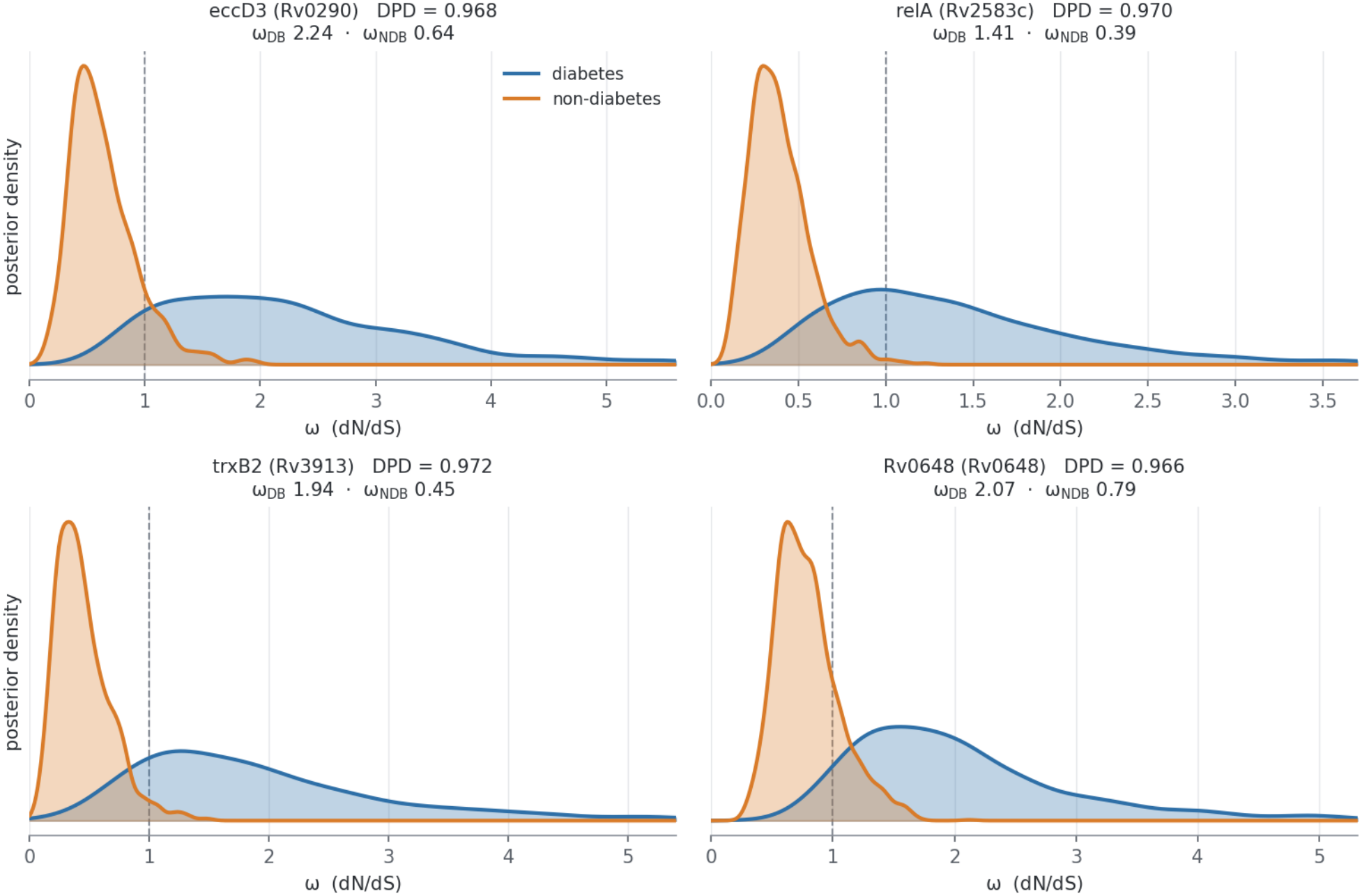
Posterior distributions of ω for four genes under positive selection discussed in the text, shown as kernel-density-smoothed histograms. The blue curve shows the posterior distribution of ω values from MCMC samples based on diabetes isolates, and the orange curve shows the ω distribution for the non-diabetes cohort; the dashed vertical marks ω = 1, where a gene is neutral. The DB distribution is shifted significantly to the right of the NDB distribution, reflecting a higher ω and thus dN/dS is higher in the diabetes cohort for these genes.

High DPD scores imply that these genes have an enrichment of non-synonymous mutations over synonymous mutations in the diabetes isolates relative to the mutation rates observed in the non-diabetes samples. The counts of NS and S mutations are shown for these same genes in Table 3 (as an augmentation of Table 2). Note that although there are more non-diabetes isolates, the relative proportion of NS to S mutations is higher for diabetes isolates than the proportion for non-diabetes; this holds for all 18 genes in Tables 2 and 3. This enrichment in NS counts for genes under positive selection in diabetes isolates can be seen in bar charts of the allele counts in Figure 3, panels (a) to (d). Panels (e) to (h) of the same figure are examples of negative selection and are discussed below. Relative pN/pS scores are also illustrated in Supplemental Figure S3 for a comparison of genes under positive selection (DPD>0.95), neutral selection (DPD ∼0.5), and negative selection (DPD<0.05).

**Figure 3.**
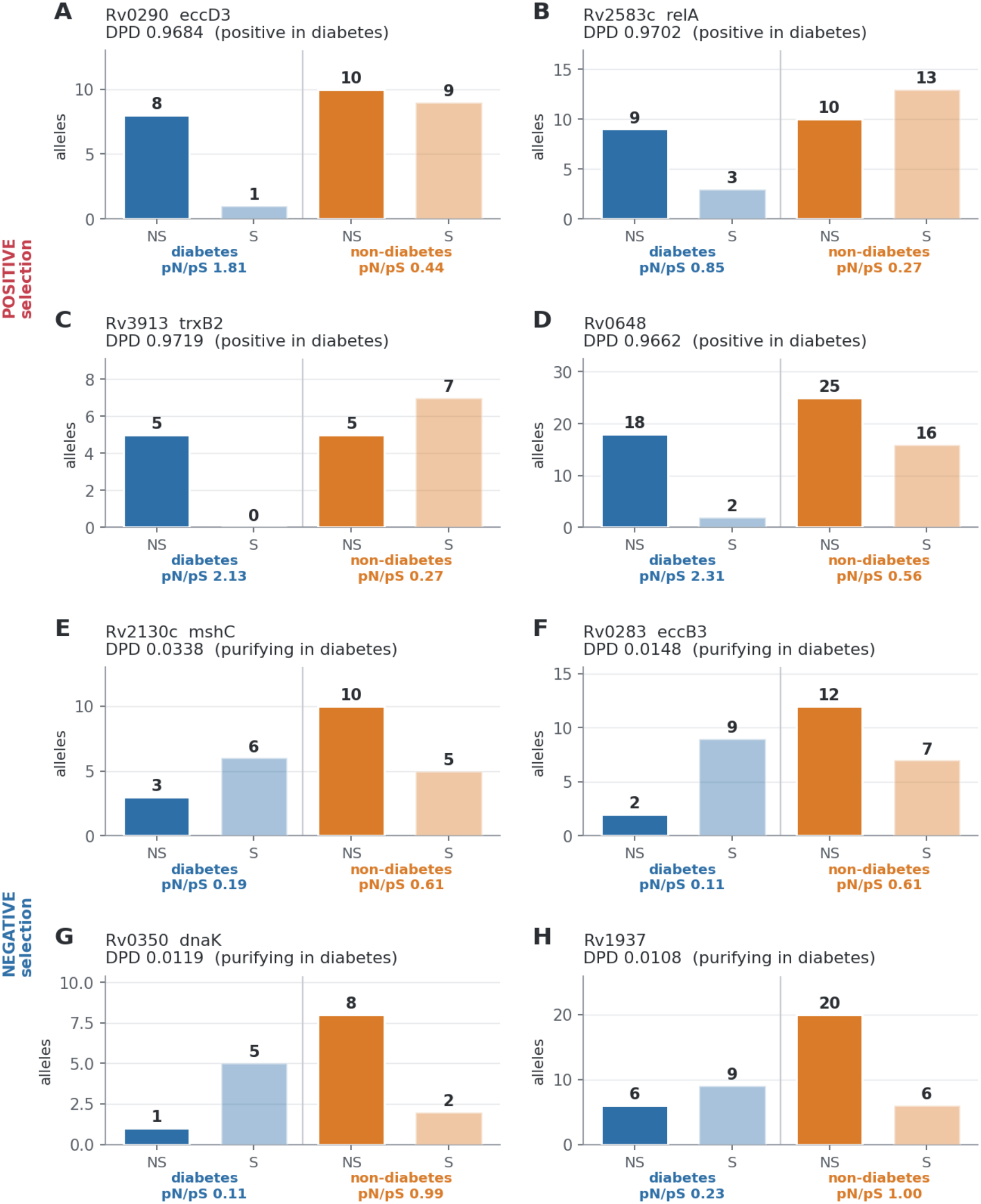
Allele counts for genes under selection, divided by type (synonymous (S) vs non-synonymous (NS) and cohort (diabetes vs non-diabetes). Panels (a) to (d) are the four genes under positive selection in diabetes discussed in the text, *eccD3*, *relA*, *trxB2* and Rv0648. Panels (e) to (h) are four of the 14 genes under negative selection: *mshC*, *eccB3* and *dnaK*, plus Rv1937; they are examples of negative selection and are discussed below.

**Table 3.** Additional data on positively selected genes from Table 2: Allele counts for both cohorts (DB and NDB) divided into synonymous (S) and nonsynonymous (NS), pN/pS for each cohort, Δlog_2_(pN/pS) (DB vs NDB), and χ^2^ for significance of difference in NS/S proportions between cohorts.

| **DPD rank** | **Gene ID** | **Name** | **DB NS/S** | **NDB NS/S** | **DB pN/pS** | **NDB pN/pS** | **Δlog<sub>2</sub>(pN/pS)** | **Δlog<sub>2</sub>(pN/pS) rank** | **χ<sup>2</sup>** | **P-value** | **χ<sup>2</sup> rank** |
|---|---|---|---|---|---|---|---|---|---|---|---|
| 2 | Rv2650c | - | 13/3 | 16/21 | 1.231 | 0.2716 | 2.18 | 69 | 6.512 | 0.01072* | 2 |
| 3 | Rv2350c | *plcB* | 7/0 | 13/21 | 2.659 | 0.2113 | 3.653 | 3 | 7.204 | 0.007276* | 1 |
| 5 | Rv3193c | - | 17/5 | 20/17 | 1.027 | 0.3995 | 1.363 | 320 | 3.181 | 0.07451 | 61 |
| 9 | Rv2812 | - | 8/2 | 6/9 | 1.063 | 0.2481 | 2.099 | 81 | 3.896 | 0.0484* | 23 |
| 10 | Rv0855 | *far* | 3/2 | 3/10 | 0.4726 | 0.1289 | 1.875 | 129 | 2.215 | 0.1366 | 162 |
| 11 | Rv3913 | *trxB2* | 5/0 | 5/7 | 2.128 | 0.2661 | 3 | 14 | 3.5 | 0.06137 | 41 |
| 12 | Rv2583c | *relA* | 9/3 | 10/13 | 0.8459 | 0.2658 | 1.67 | 169 | 3.157 | 0.07558 | 63 |
| 16 | Rv3635 | - | 4/2 | 4/11 | 0.6452 | 0.1613 | 2 | 118 | 2.908 | 0.08816 | 78 |
| 17 | Rv0290 | *eccD3* | 8/1 | 10/9 | 1.81 | 0.4424 | 2.032 | 85 | 3.497 | 0.06149 | 42 |
| 19 | Rv0648 | - | 18/2 | 25/16 | 2.314 | 0.5589 | 2.05 | 84 | 5.444 | 0.01963* | 7 |
| 21 | Rv0373c | - | 17/4 | 18/13 | 1.193 | 0.4496 | 1.407 | 307 | 2.98 | 0.08428 | 74 |
| 23 | Rv3377c | - | 8/1 | 14/9 | 1.401 | 0.467 | 1.585 | 240 | 2.364 | 0.1242 | 133 |
| 24 | Rv1496 | - | 3/1 | 4/10 | 0.7483 | 0.1701 | 2.138 | 77 | 2.822 | 0.09299 | 84 |
| 25 | Rv2813 | - | 5/0 | 6/6 | 2.111 | 0.3519 | 2.585 | 38 | 2.524 | 0.1121 | 114 |
| 26 | Rv3740c | - | 7/0 | 7/6 | 2.917 | 0.4168 | 2.807 | 18 | 3.2 | 0.07364 | 57 |
| 29 | Rv0205 | - | 6/0 | 6/6 | 2.704 | 0.3863 | 2.807 | 17 | 3.094 | 0.07859 | 66 |
| 31 | Rv0271c | *fadE6* | 5/1 | 6/10 | 1.057 | 0.2243 | 2.237 | 64 | 3.667 | 0.05551 | 34 |
| 32 | Rv2922c | *smc* | 11/2 | 15/14 | 1.404 | 0.3744 | 1.907 | 126 | 4.118 | 0.04244* | 20 |

The fact that the genes listed in Table 2 exhibit positive selection specifically in TBDM patients suggests that genetic variants in these genes could affect protein function in a way that provides a unique survival advantage in patients with diabetes. Figure 4 shows the location of the non-synonymous mutations observed among the diabetes isolates for four of the genes with significant positive selection: *eccD3*, *relA*, *trxB2*, and Rv0648, shown in panels (a) to (d), respectively.

**Figure 4.**
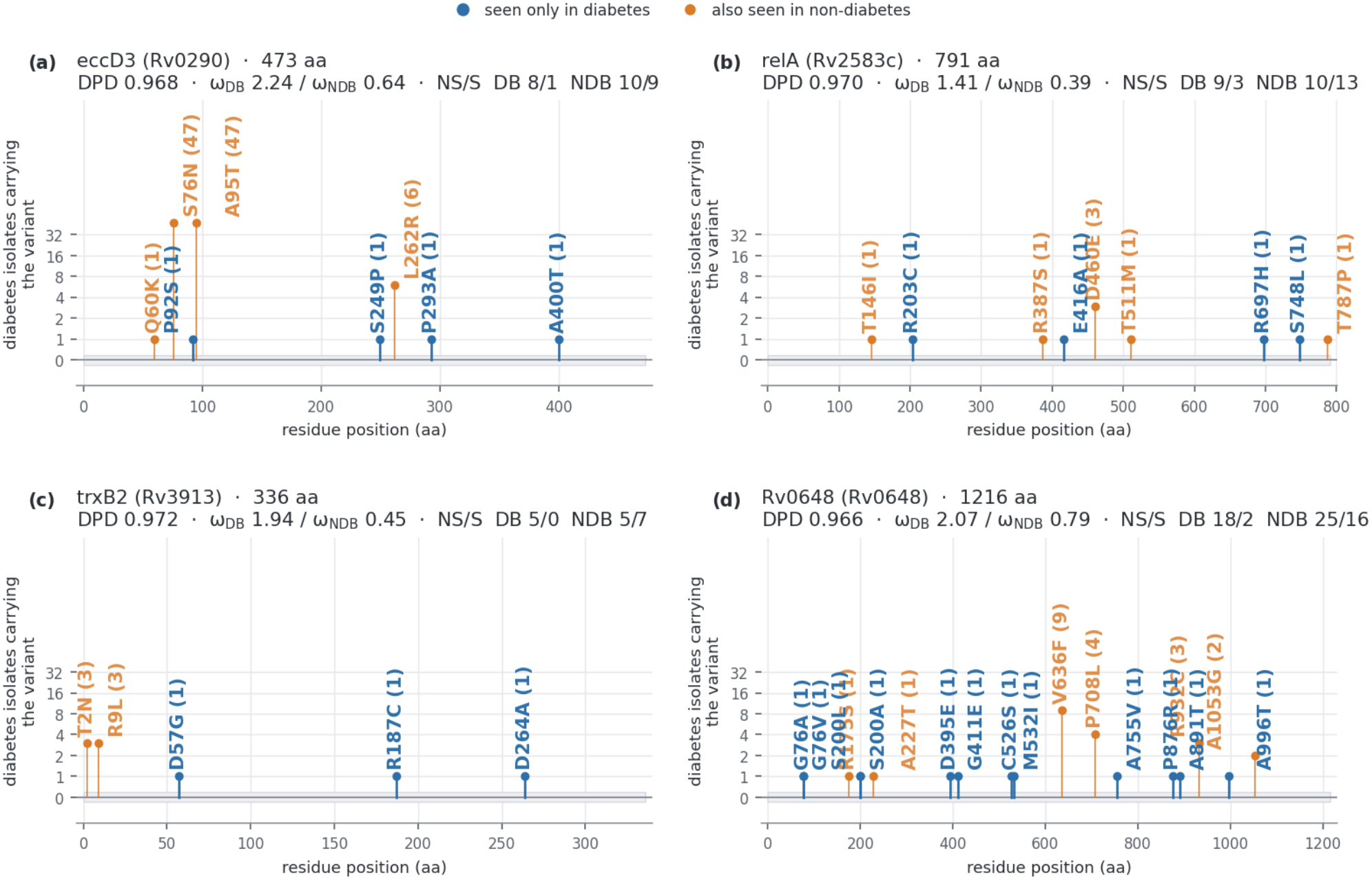
Amino-acid genetic variant maps for the four genes discussed in the text: (a) *eccD3*, (b) *relA*, (c) *trxB2*, (d) Rv0648. Each needle is a nonsynonymous variant carried by at least one diabetes isolate, drawn at its residue position in the open-reading frame. Variants seen only in the diabetes cohort are in blue, and those also present in the non-diabetes cohort are in orange. The label gives the residue change and the number of diabetes isolates carrying it, and needle height reflects the count on a log_2_ scale.

### Comparison of genes under positive selection specifically in diabetes using pN/pS

To assess the credibility of the genes under positive selection identified by the DPD method, we also calculated and compared the ranking of genes by pN/pS, a frequentist method for evaluating selection (43). From the mutation counts in a given cohort, one can calculate the pN/pS value for each gene. For a comparison between two cohorts (such as diabetes vs non-diabetes), we ranked genes based on the difference of logarithms of pN/pS, which we call Δlog₂(pN/pS) (see Methods). The Δlog₂(pN/pS) scores for the genes selected by DPD (from Table 2) are also shown in Table 3, and the full table for all 4,018 genes is provided as Supplemental Datafile S2. Figure S3 shows the per-cohort log₂(pN/pS) values for the genes discussed here. The two metrics largely agree. The Δlog₂(pN/pS) score is greater than 0 for all 18 of the genes in Table 2, and across all 4,018 genes the Spearman rank correlation between DPD and Δlog₂(pN/pS) is 0.92. By itself, Δlog₂(pN/pS) does not take certainty into account. Ranking based on Δlog₂(pN/pS) alone scores some genes highly even when their estimates are based on very low mutation counts. Therefore, we use a χ^2^ test on the allele counts to determine if there is a significant difference in NS vs S allele proportions for each gene as a function of cohort (DB vs NDB). (Figure S4; see also Supplemental Material, “Ranking by Δlog2(pN/pS), DPD, and χ2”.) Supplemental Figure S5 demonstrates the correlation between DPD and Δlog2(pN/pS).

The χ^2^ test helps filter out uncertain genes: of the 20 highest-ranked genes by Δlog₂(pN/pS), 17 do not reach the threshold (χ^2^ > 3.84, df = 1). However, among the top 18 ranked genes by DPD in Table 2, 15 of them had a χ^2^ p-value < 0.1, showing that the relative proportion of nonsynonymous substitutions is higher in the diabetes cohort than in the non-diabetes cohort.

### Evaluation of genes under positive selection specifically in diabetes using maximum likelihood (PAML)

To confirm the genes identified in Table 2 as being under significant positive selection in TB patients with diabetes using an independent computational method, we used PAML, which fits parameters in an evolutionary model to sequence data using maximum likelihood (44). A phylogenetic tree was generated using TNT (45) for the 922 isolates. The phylogeny exhibited deep, high-level branches that recapitulated the clustering of the isolates by lineages (see Supplemental Figure S6).

To use PAML to compare selection parameters in two subpopulations (diabetes vs non-diabetes), we exploited PAML’s ability to calculate separate ω parameters for different subsets of isolates (using taxon labels) (the branch-specific model, or M2). We assigned the DB isolates as group 1 and the NDB isolates as group 2. Since the DB and NDB isolates are interleaved across the lineages (see Supplemental Figure S7), this is not the usual branch-specific use of M2; separate subtrees for DB and NDB cohorts had to be extracted and rejoined (see Methods). After running PAML, we obtained two estimates of ω (ω_DB_ and ω_NDB_) for each gene. (1,404 genes could not be fitted because one of the four categories of allele counts was zero, a limitation that GenomegaMap avoids through its use of priors on the model parameters.) Significance was assessed by a likelihood-ratio test (LRT) (46) of M2 against the one-parameter model M0 (with a common omega shared by all branches), taking 2ΔLL > 3.84 as significant (p-value<0.05 by χ^2^ test, df=1).

Figure 5 shows the signed 2ΔLL scores from PAML plotted against DPD for the 2,455 genes that could be fitted. The plot illustrates that DPD scores (derived from GenomegaMap) and log-likelihood ratios (from PAML) are strongly correlated; genes with the highest (or lowest) DPD scores also have the greatest statistical significance by the LR test in PAML. Of the candidate genes in Table 2, 11 could be fitted by PAML, and 9 of those have a p-value < 0.1 based on LRT, including eccD3 (p-value = 0.048) (Table 4). This reinforces the detection of positive selection in these genes specifically in patients with TBDM. Taken together, the count-based pN/pS comparison and the phylogenetic Maximum Likelihood analysis both support the genes selected by DPD.

**Figure 5.**
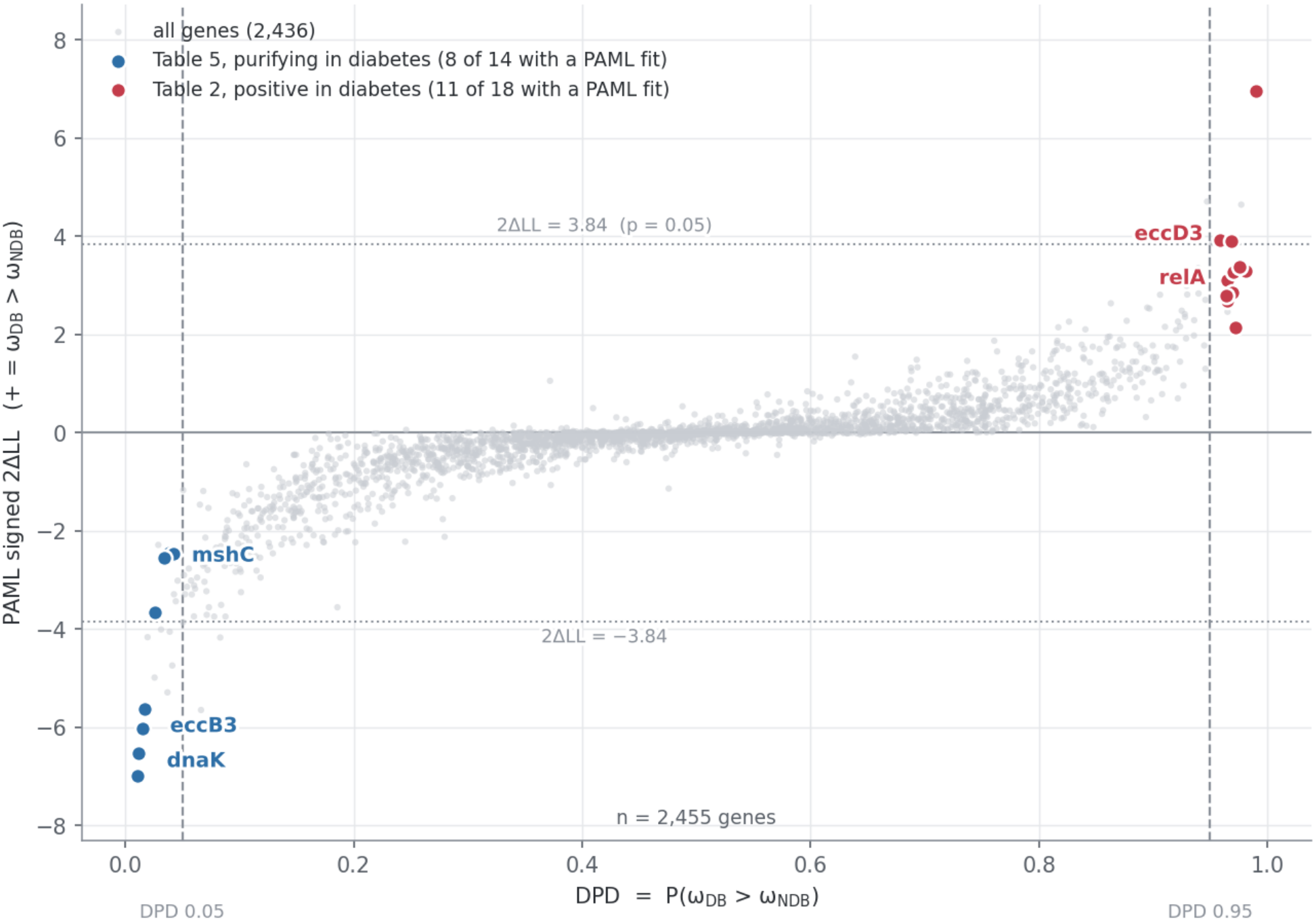
Scatterplot of DPD (x axis) against the PAML branch-model signed 2ΔLL (y axis), showing correlation between the two metrics. Grey points are the 2,436 genes that could be fit by PAML, red points are the genes under positive selection in diabetes, and blue points are those under purifying selection. The dashed verticals mark DPD significance thresholds of 0.05 and 0.95.

**Table 4.** PAML analysis of positively selected genes from Table 2 using the branch model. Note that the 2ΔLL scores for all genes are relatively high and close to or above the significance threshold of 3.84 at df = 1.

| **DPD rank** | **Gene ID** | **Name** | **PAML ω<sub>DB</sub>** | **PAML ω<sub>NDB</sub>** | **2ΔLL** | **P-value** |
|---|---|---|---|---|---|---|
| 2 | Rv2650c | - | 1.961 | 0.3441 | 6.957 | 0.0084 * |
| 5 | Rv3193c | - | 1.533 | 0.5305 | 3.303 | 0.0692 |
| 9 | Rv2812 | - | 1.596 | 0.3043 | 3.376 | 0.0661 |
| 10 | Rv0855 | *far* | 0.675 | 0.1349 | 2.141 | 0.1434 |
| 12 | Rv2583c | *relA* | 1.33 | 0.3409 | 3.274 | 0.0704 |
| 16 | Rv3635 | - | 0.9752 | 0.1785 | 2.861 | 0.0907 |
| 17 | Rv0290 | *eccD3* | 4.043 | 0.5664 | 3.911 | 0.0480 * |
| 21 | Rv0373c | - | 1.836 | 0.598 | 3.112 | 0.0777 |
| 23 | Rv3377c | - | 3.46 | 0.6724 | 2.683 | 0.1015 |
| 24 | Rv1496 | - | 1.41 | 0.1885 | 2.802 | 0.0942 |
| 31 | Rv0271c | *fadE6* | 2.283 | 0.2743 | 3.918 | 0.0478 * |

*Some of the genes from Table 2 were not tested due to one cohort having no synonymous, or no nonsynonymous, allele, so ω is undefined and could not be fitted. 2 genes exceeded the time limit.*

### Bayesian analysis of genes under negative selection specifically in TB patients with diabetes

In addition to identifying genes under positive selection in TBDM isolates, Differential Bayesian analysis can also be used to identify genes under negative selection in this same cohort (compared to non-diabetes). Genes with a DPD < 0.05 would be those for which the non-synonymous substitution rate in patients with diabetes (relative to the synonymous rate) is significantly *suppressed* compared to patients without diabetes. Negative selection would suggest that these genes might become more conserved in the unique environment of patients with diabetes. Fourteen genes meet the purifying-selection criteria (see Methods), and all 14 are shown in Table 5.

**Table 5.**
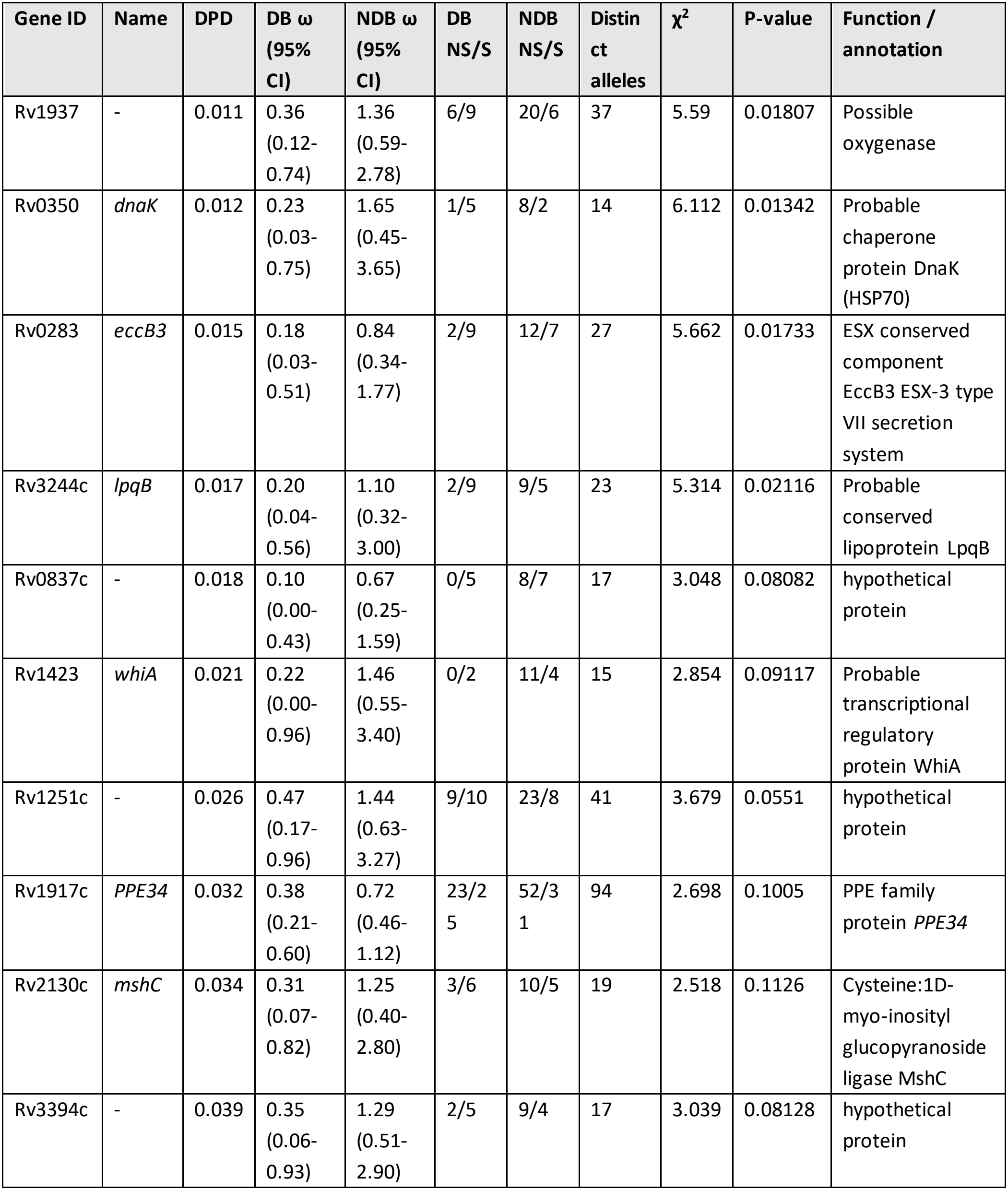
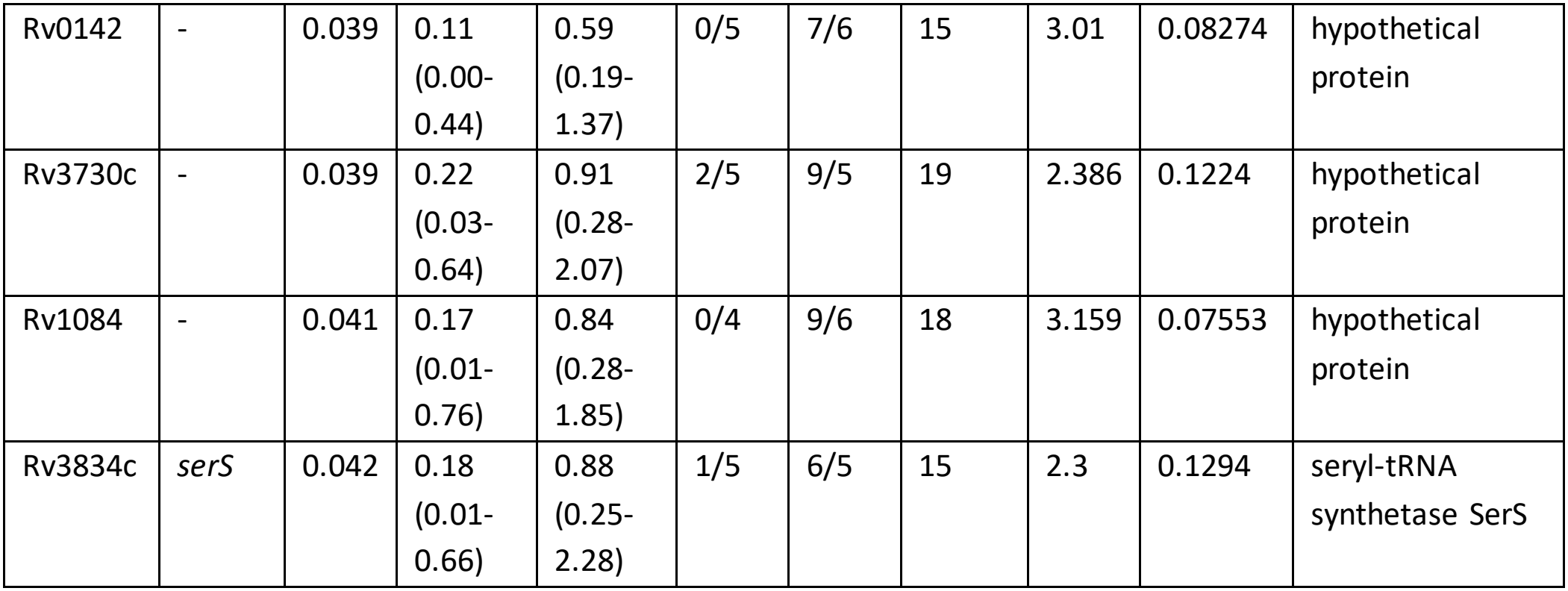
Genes under negative selection in diabetes (DPD method, comparing DB vs NDB cohorts). Criteria: DPD < 0.05, ω_DB_ CI entirely below 1, ω_NDB_ CI spanning 1, with at least 14 distinct alleles (922 pooled).

| **Gene ID** | **Name** | **DPD** | **DB ω (95% CI)** | **NDB ω (95% CI)** | **DB NS/S** | **NDB NS/S** | **Distinct alleles** | **χ<sup>2</sup>** | **P-value** | **Function / annotation** |
|---|---|---|---|---|---|---|---|---|---|---|
| Rv1937 | - | 0.011 | 0.36 (0.12-0.74) | 1.36 (0.59-2.78) | 6/9 | 20/6 | 37 | 5.59 | 0.01807 | Possible oxygenase |
| Rv0350 | *dnaK* | 0.012 | 0.23 (0.03-0.75) | 1.65 (0.45-3.65) | 1/5 | 8/2 | 14 | 6.112 | 0.01342 | Probable chaperone protein DnaK (HSP70) |
| Rv0283 | *eccB3* | 0.015 | 0.18 (0.03-0.51) | 0.84 (0.34-1.77) | 2/9 | 12/7 | 27 | 5.662 | 0.01733 | ESX conserved component EccB3 ESX-3 type VII secretion system |
| Rv3244c | *lpqB* | 0.017 | 0.20 (0.04-0.56) | 1.10 (0.32-3.00) | 2/9 | 9/5 | 23 | 5.314 | 0.02116 | Probable conserved lipoprotein LpqB |
| Rv0837c | - | 0.018 | 0.10 (0.00-0.43) | 0.67 (0.25-1.59) | 0/5 | 8/7 | 17 | 3.048 | 0.08082 | hypothetical protein |
| Rv1423 | *whiA* | 0.021 | 0.22 (0.00-0.96) | 1.46 (0.55-3.40) | 0/2 | 11/4 | 15 | 2.854 | 0.09117 | Probable transcriptional regulatory protein WhiA |
| Rv1251c | - | 0.026 | 0.47 (0.17-0.96) | 1.44 (0.63-3.27) | 9/10 | 23/8 | 41 | 3.679 | 0.0551 | hypothetical protein |
| Rv1917c | *PPE34* | 0.032 | 0.38 (0.21-0.60) | 0.72 (0.46-1.12) | 23/25 | 52/31 | 94 | 2.698 | 0.1005 | PPE family protein *PPE34* |
| Rv2130c | *mshC* | 0.034 | 0.31 (0.07-0.82) | 1.25 (0.40-2.80) | 3/6 | 10/5 | 19 | 2.518 | 0.1126 | Cysteine:1D-myo-inosityl glucopyranoside ligase MshC |
| Rv3394c | - | 0.039 | 0.35 (0.06-0.93) | 1.29 (0.51-2.90) | 2/5 | 9/4 | 17 | 3.039 | 0.08128 | hypothetical protein |
| Rv0142 | - | 0.039 | 0.11 (0.00-0.44) | 0.59 (0.19-1.37) | 0/5 | 7/6 | 15 | 3.01 | 0.08274 | hypothetical protein |
| Rv3730c | - | 0.039 | 0.22 (0.03-0.64) | 0.91 (0.28-2.07) | 2/5 | 9/5 | 19 | 2.386 | 0.1224 | hypothetical protein |
| Rv1084 | - | 0.041 | 0.17 (0.01-0.76) | 0.84 (0.28-1.85) | 0/4 | 9/6 | 18 | 3.159 | 0.07553 | hypothetical protein |
| Rv3834c | *serS* | 0.042 | 0.18 (0.01-0.66) | 0.88 (0.25-2.28) | 1/5 | 6/5 | 15 | 2.3 | 0.1294 | seryl-tRNA synthetase SerS |

Among the genes with the strongest evidence for negative selection in diabetes are *mshC*, *dnaK*, and *eccB3*. Both MshC and DnaK are involved in stress responses. MshC is an enzyme in the mycothiol biosynthesis pathway, which plays a role in maintaining redox balance intracellularly (57). DnaK is a chaperone that facilitates the response to protein unfolding during stress (58). EccB3 is another component of the ESX-3 type VII secretion system (59). While EccD3 showed evidence for increased non-synonymous mutations in patients with diabetes (which could represent adaptive mutations), EccB3 exhibits a decreased non-synonymous mutation rate, suggesting it could be more conserved in patients with diabetes. The allele counts for each of these genes are shown in Figure 3, panels (e) to (h). The potential roles these genes could play in infection in TBDM patients are discussed below.

## Discussion

In this paper, we applied Differential Bayesian analysis to identify genes in the *M. tuberculosis* genome associated with TB infections in patients with diabetes through analysis of evolutionary selection in genome sequences. Excess non-synonymous mutations (above the synonymous rate) in a gene can signal selection pressures in traditional dN/dS analysis and could represent adaptive mutations. To enhance specificity, we performed a comparative analysis of selection between two populations of clinical isolates – those from patients with diabetes and those without. The candidate genes were those with higher ω (dN/dS) in patients with diabetes compared with those without diabetes (ω_DB_ > ω_NDB_) (and ω_DB_ > 1). To determine statistical significance, we exploited MCMC samples of the posterior distribution of ω (generated by GenomegaMap), which encapsulates the uncertainty in the estimates, to select genes with >95% probability that ω_DB_ > ω_NDB_. This differential analysis helped filter out genes that would appear to be under positive selection in arbitrary collections of *Mtb* clinical isolates, including drug-resistance genes such as *pncA* and *rpoB*, leaving genes that are specifically under positive selection in patients with diabetes. The excess non-synonymous mutations observed in affected genes could be adaptive to the unique pressures experienced in TBDM patients and could shed light on genes and pathways that could be sensitive to these pressures.

Several of the genes with significantly increased positive selection in patients with diabetes are related to stress responses, including RelA, TrxB2, and EccD3. By the same Differential Bayesian analysis method, we were also able to identify genes under significantly more negative selection in the DB cohort than the NDB cohort (ω_DB_ < ω_NDB_), suggesting they are more conserved in patients with diabetes, including EccB3, DnaK, and MshC, also involved in stress response pathways. RelA is a key member of the stringent response, generating ppGpp when translation becomes stalled due to depletion of amino acid pools (60). DnaK is a chaperone that responds to protein unfolding induced by various stress conditions, including oxidative stress (58), which could be augmented in diabetes. In fact, both DnaK and RelA are members of the SigE stress-response pathway (61–63). MshC is an enzyme in the pathway for synthesizing mycothiol, which mycobacteria use to maintain redox homeostasis, especially as a defense against thiol stress (64). Similarly, TrxB2 is a thioredoxin reductase involved in maintaining the intracellular redox balance. TrxB2 is a member of the SigH regulon for oxidative stress response (65), and depletion mutants of TrxB2 are attenuated in mice (49). Diversifying selection in these genes could reflect additional stresses encountered by TB bacilli during infection in patients with diabetes, such as due to a heightened oxidative environment (31, 66).

Other genes under differential selection in DB patients are involved in cell-wall synthesis and could represent adaptive mutations to the perturbed host immune response in patients with diabetes (22). Rv0648, Rv3377c, and PlcB are differentially under positive selection. Rv0648 is an alpha-mannosidase, which could affect mannose-capping of LAM (lipoarabinomannan), an immunogenic polysaccharide recognized by TLR-2 (67). PlcB is a phospholipase, which can modulate levels of phospholipids such as phosphatidylinositol mannosides (PIMs) in the mycobacterial cell wall, also recognized by the immune system (68). These enzymes could modulate the immune response by affecting recognition/detection of infecting bacilli or stimulation of cytokine production, which are frequently mediated through cell-wall glycolipids as antigens in mycobacteria. Rv3377c is a known virulence gene that directly interacts with host immune cells; it is a terpene cyclase that, with Rv3378c, generates tuberculosinyladenosine (1-TbAd), which is secreted and can manipulate the pH inside lysosomes, reducing acidic stress inside host macrophages (69).

Another group of positively and negatively selected genes in TBDM is involved in iron acquisition. Iron limitation is a hallmark defense of γ-IFN-activated macrophages (70). It is notable that EccD3 is under positive selection and EccB3 is under negative selection in the DB cohort. Both are subunits of the ESX-3 type VII secretion system that form a pore complex and secrete various peptide substrates (50). ESX-3 has been demonstrated to play a role in the siderophore-dependent pathway for iron acquisition (71), and knockouts of ESX-3 components shift the cells to reliance on other pathways for iron acquisition in vitro (51). We also observed positive selection in Rv0205, which is implicated in heme uptake, a distinct mechanism for iron acquisition in mycobacteria (72). Finally, Rv3193c, also under positive selection specifically in the TBDM cohort, is an integral membrane rhomboid protease that has been shown to be involved in iron acquisition because a deletion mutant showed increased sensitivity in iron-depleted media (73), though the mechanism remains unclear (possibly through cleaving anti-sigma factors, thus affecting regulation of the low-iron response).

Iron is not only an essential cofactor for many metabolic enzymes (aconitase, ferredoxins), transcription factors (e.g. *WhiB* family), and members of the electron transport chain (e.g. via cytochromes), but it also plays a central role in the oxidative response through proteins such as catalase (KatG) and superoxide dismutase (SodA) (74). It is conceivable that patients with diabetes have an enhanced oxidative environment that puts extra oxidative stress on *Mtb* bacilli, extending beyond the usual generation of ROS by NADPH oxidase (NOX-2) in macrophages (75). This is consistent with the hypothesis of ROS-generation as a side effect of increased host glycolysis during hyperglycemic episodes (31). Selection signals in MshC and TrxB2, mentioned above, also support this hypothesis.

The candidate genes identified through Differential Bayesian analysis as being under positive (or negative) selection specifically in patients with diabetes compared with the NDB cohort were supported by two other independent computational methods: pN/pS analysis and PAML (maximum likelihood). Both methods had to be adapted to compare selection between two populations of isolates. For pN/pS, we ran the calculation independently on each cohort. Then we took the difference of logs, producing Δlog₂(pN/pS) as a score. Furthermore, to determine statistical significance, we applied a χ^2^ test to the mutation counts to assess whether the number of NS and S mutations observed in each gene differed significantly as a function of diabetes status. For PAML, we extracted two subtrees from a phylogeny of the whole collection (922 isolates) and recombined them and then used the branch model (M2) in PAML to evaluate independent ω parameters for these two subtrees. The likelihood of the resulting model was compared to that for a common estimate of ω for the whole phylogeny (M0) using a likelihood-ratio test (LRT) (46), to determine which genes had a significant difference in selection in the two cohorts. This differs from the usual use of M2 for computing branch-specific ω values, because the isolates from the diabetes cohort were spread across the phylogeny, interleaved with isolates from patients without diabetes. While all three methods utilize the same genomic sequence (mutational) data, they rely on distinct computational models: pN/pS is a frequentist (count-based) model, PAML maximizes likelihood of a probabilistic model of sequence evolution (with mutations mapped onto a phylogenetic tree), and GenomegaMap uses a population-genetics-inspired Bayesian model that accounts for changes in observed codon frequencies. Nevertheless, the two alternative methods (pN/pS and PAML), as adapted for comparing differential selection in genes between populations, gave results concordant with the DPD method (as shown in Figure S8), with high rank correlations (0.922 for pN/pS with DPD (Figure S5), and 0.926 for PAML with DPD (Figure 5)). This reinforces the confidence that the genes identified by DPD are under genuine positive (or negative) selection pressure specifically in TB patients with diabetes.

One limitation of this study is the limited number of *Mtb* clinical isolates available in SRA that have been explicitly labeled as having diabetes (based on clinical assessment) (178 isolates combined from two sequencing studies). However, these were matched with a cohort of 744 isolates explicitly labeled as non-diabetes from the same regions (with similar lineage and resistance profiles). Although the studies involved patients from multiple geographic regions and represented multiple *Mtb* lineages (primarily L2 and L4), the results might be improved by adding isolates from more patients with diabetes. Despite the limited number of isolates from patients with diabetes, we observed mutations in many genes (median of 11 alleles per gene), allowing the evaluation of selection on most genes (only 28 genes had no mutations at all) (see Supplemental Figure S2).

Another limitation of this study is that drug resistance was inferred based on the presence of genotypic markers (from TB-Profiler). The results regarding lack of association of TB drug resistance with the diabetes cohort might be enhanced if data from clinical drug-susceptibility testing (DST profiles) had been available for these isolates.

## Acknowledgements

Research reported in this publication was supported by the National Institutes of Health under award number P01AI143575. One hundred percent of the total project costs were financed with Federal money. The content is solely the responsibility of the authors and does not necessarily represent the official views of the National Institutes of Health.

## Supplemental Datafile Legends

**Datafile S1.** Expanded composition of the isolates used in this study: accessions, cohort, origin, lineage and drug-resistance genotype.

| **Column** | **Description** |
|---|---|
| SRA run | NCBI Sequence Read Archive run accession for the raw reads |
| Cohort | diabetes or non-diabetes, from the clinical assessment reported by the source study |
| Study | source study: TANDEM (Peru, Indonesia) or MEX-TB (Mexico) |
| Country | country the isolate was collected in |
| Lineage | *M. tuberculosis* complex lineage called by TB-Profiler |
| Sub-lineage | sub-lineage called by TB-Profiler |
| Spoligotype | spoligotype predicted by TB-Profiler, '-' when none was called |
| Median depth | median read depth across the target regions |
| Reads mapped (%) | percentage of reads mapping to the H37Rv reference |
| Reads mapped (n) | number of reads mapping to the reference |
| Resistance type | TB-Profiler resistance category: Sensitive, RR-TB, HR-TB, MDR-TB, Pre-XDR-TB or Other |
| DR variants (n) | number of known drug-resistance variants detected |
| Other variants (n) | number of other variants detected |
| rifampicin | resistance genotype called by TB-Profiler for this drug:<br>R = resistant, '-' = no resistance variant found |
| isoniazid | R = resistant, '-' = no resistance variant found |
| ethambutol | R = resistant, '-' = no resistance variant found |
| pyrazinamide | R = resistant, '-' = no resistance variant found |
| moxifloxacin | R = resistant, '-' = no resistance variant found |
| levofloxacin | R = resistant, '-' = no resistance variant found |
| bedaquiline | R = resistant, '-' = no resistance variant found |
| delamanid | R = resistant, '-' = no resistance variant found |
| pretomanid | R = resistant, '-' = no resistance variant found |
| linezolid | R = resistant, '-' = no resistance variant found |
| streptomycin | R = resistant, '-' = no resistance variant found |
| amikacin | R = resistant, '-' = no resistance variant found |
| kanamycin | R = resistant, '-' = no resistance variant found |
| capreomycin | R = resistant, '-' = no resistance variant found |
| clofazimine | R = resistant, '-' = no resistance variant found |
| ethionamide | R = resistant, '-' = no resistance variant found |
| para-aminosalicylic acid | R = resistant, '-' = no resistance variant found |
| cycloserine | R = resistant, '-' = no resistance variant found |

**Datafile S2.** Data for all 4,018 genes, diabetes vs non-diabetes: DPD, counts, pN/pS, distinct alleles, PE/PPE family, χ^2^ and PAML analysis.

| **Column** | **Description** |
|---|---|
| Gene ID | H37Rv locus tag |
| Gene name | gene symbol where one exists, otherwise '-' |
| Function / annotation | H37Rv functional annotation |
| Protein length (aa) | length of the encoded protein in amino acids |
| Possible syn sites | number of sites at which a synonymous change is possible, summed over codons |
| Possible nsyn sites | number of sites at which a nonsynonymous change is possible, summed over codons |
| PE/PPE family | PPE, PE_PGRS, PE for a plain PE gene, or '-' for everything else. |
| DPD rank | genome-wide rank by DPD, 1 = strongest, out of 4018 |
| DPD | P(ω of the first group > ω of the second), from 10,000 paired posterior draws |
| ω<sub>DB</sub> mean | posterior mean ω in the diabetes isolates |
| ω<sub>DB</sub> CI2.5 | lower bound of the 95% credible interval on ω<sub>DB</sub> |
| ω<sub>DB</sub> CI97.5 | upper bound of the 95% credible interval on ω<sub>DB</sub> |
| ω<sub>NDB</sub> mean | posterior mean ω in the non-diabetes isolates |
| ω<sub>NDB</sub> CI2.5 | lower bound of the 95% credible interval on ω<sub>NDB</sub> |
| ω<sub>NDB</sub> CI97.5 | upper bound of the 95% credible interval on ω<sub>NDB</sub> |
| DB n Syn | synonymous alleles observed in the diabetes isolates |
| DB n Nsyn | nonsynonymous alleles observed in the diabetes isolates |
| DB pN/pS | pN/pS computed within the diabetes isolates |
| log<sub>2</sub>(*pN/pS<sub>DB</sub>*) | base-2 logarithm of the diabetes pN/pS |
| NDB n Syn | synonymous alleles observed in the non-diabetes isolates |
| NDB n Nsyn | nonsynonymous alleles observed in the non-diabetes isolates |
| NDB pN/pS | pN/pS computed within the non-diabetes isolates |
| log<sub>2</sub>(*pN/pS<sub>NDB</sub>*) | base-2 logarithm of the non-diabetes pN/pS |
| Distinct alleles (922 pooled) | nonsynonymous plus synonymous alleles for the gene with all 922 isolates analysed as one group, so an allele carried in both cohorts is counted once. |
| Δlog<sub>2</sub>(pN/pS) | log2 pN/pS of the first group minus that of the second |
| Δlog<sub>2</sub>(pN/pS) rank | genome-wide rank by that difference, 1 = largest |
| χ<sup>2</sup> | Pearson χ<sup>2</sup> on the 2x2 table of nonsynonymous and synonymous counts, no Yates correction |
| χ<sup>2</sup> P-value | P-value of that statistic at 1 degree of freedom |
| χ<sup>2</sup> rank | genome-wide rank by χ<sup>2</sup>, 1 = largest |
| PAML status | whether the branch model could be fitted, and if not, why: not run because the gene is too large, too many haplotypes, no synonymous or no nonsynonymous change in a cohort so ω is undefined, or ω pinned at an optimiser boundary |
| PAML ω<sub>DB</sub> | ω fitted by codeml to the diabetes clade under the two-ratio branch model |
| PAML ω<sub>NDB</sub> | ω fitted by codeml to the non-diabetes clade |
| PAML 2ΔLL | twice the log-likelihood difference between the two-ratio and one-ratio models |
| PAML signed 2ΔLL | the same statistic signed positive when ω is higher in diabetes |
| PAML P-value | P-value of the likelihood ratio test at 1 degree of freedom |
| PAML sig(df=1) | whether 2ΔLL exceeds 3.84, the 0.05 critical value at 1 degree of freedom |
| PAML haplotypes | number of unique sequences the alignment collapsed to |

**Datafile S3.** Positive selection in the 922 isolates pooled into a single cohort (GenomegaMap)

| **Column** | **Description** |
|---|---|
| Rank | position in this sheet, 1 = highest posterior mean ω |
| Gene ID | H37Rv locus tag, e.g. Rv0290 |
| Name | gene symbol where one exists, otherwise '-' |
| ω (95% CI) | posterior mean ω with its 95% credible interval |
| 95% CI lower bound | lower bound of that interval; the significance criterion is that it exceeds 1 |
| NS/S | nonsynonymous over synonymous allele counts |
| pN/pS | pN divided by pS; the +1 pseudocount is applied to every gene |
| Function / annotation | H37Rv functional annotation |
| Gene name | gene symbol where one exists, otherwise '-' |
| Protein length (aa) | length of the encoded protein in amino acids |
| Possible syn sites | number of sites at which a synonymous change is possible, summed over codons |
| Possible nsyn sites | number of sites at which a nonsynonymous change is possible, summed over codons |
| ω rank | genome-wide rank by posterior mean ω, 1 = highest, out of 4018 |
| ω mean | posterior mean of ω (dN/dS) over the pooled 922 isolates |
| ω median | posterior median of ω |
| ω CI2.5 | lower bound of the 95% credible interval on ω |
| ω CI97.5 | upper bound of the 95% credible interval on ω |
| CI entirely above 1 | TRUE when the whole 95% credible interval lies above 1, the criterion for this table |
| n Syn | number of synonymous alleles observed in the pooled cohort |
| n Nsyn | number of nonsynonymous alleles observed in the pooled cohort |
| pN | (observed nonsynonymous + 1) / (possible nonsynonymous sites + 1) |
| pS | (observed synonymous + 1) / (possible synonymous sites + 1) |
| log<sub>2</sub>(pN/pS) | base-2 logarithm of pN/pS, so 0 is neutral and positive values favour change |

**Datafile S4.** Positive selection in drug-resistant vs drug-sensitive isolates (205 vs 717)

| **Column** | **Description** |
|---|---|
| DPD rank | genome-wide rank by DPD, 1 = strongest, out of 4018 |
| Gene ID | H37Rv locus tag, e.g. Rv0290 |
| Name | gene symbol where one exists, otherwise '-' |
| DPD P(ω<sub>R</sub> > ω<sub>S</sub>) | probability that ω is higher in resistant than in sensitive isolates |
| Resistant ω (95% CI) | posterior mean ω in resistant isolates, with its 95% credible interval |
| Sensitive ω (95% CI) | posterior mean ω in sensitive isolates, with its 95% credible interval |
| R NS/S | nonsynonymous over synonymous allele counts in resistant isolates |
| S NS/S | nonsynonymous over synonymous allele counts in sensitive isolates |
| χ<sup>2</sup> | Pearson χ<sup>2</sup> on the 2x2 table of nonsynonymous and synonymous counts, no Yates correction |
| P-value | P-value of the χ<sup>2</sup> statistic at 1 degree of freedom |
| Function / annotation | H37Rv functional annotation |
| Gene name | gene symbol where one exists, otherwise '-' |
| Protein length (aa) | length of the encoded protein in amino acids |
| Possible syn sites | number of sites at which a synonymous change is possible, summed over codons |
| Possible nsyn sites | number of sites at which a nonsynonymous change is possible, summed over codons |
| DPD | P(ω of the first group > ω of the second), from 10,000 paired posterior draws |
| ω<sub>R</sub> mean | posterior mean ω in the drug-resistant isolates |
| ω<sub>R</sub> CI2.5 | lower bound of the 95% credible interval on ω<sub>R</sub> |
| ω<sub>R</sub> CI97.5 | upper bound of the 95% credible interval on ω<sub>R</sub> |
| ω<sub>S</sub> mean | posterior mean ω in the drug-sensitive isolates |
| ω<sub>S</sub> CI2.5 | lower bound of the 95% credible interval on ω<sub>S</sub> |
| ω<sub>S</sub> CI97.5 | upper bound of the 95% credible interval on ω<sub>S</sub> |
| R n Syn | synonymous alleles observed in the drug-resistant isolates |
| R n Nsyn | nonsynonymous alleles observed in the drug-resistant isolates |
| R pN/pS | pN/pS computed within the drug-resistant isolates |
| log<sub>2</sub>(*pN/pS<sub>R</sub>*) | base-2 logarithm of the resistant pN/pS |
| S n Syn | synonymous alleles observed in the drug-sensitive isolates |
| S n Nsyn | nonsynonymous alleles observed in the drug-sensitive isolates |
| S pN/pS | pN/pS computed within the drug-sensitive isolates |
| log<sub>2</sub>(*pN/pS<sub>S</sub>*) | base-2 logarithm of the sensitive pN/pS |
| Distinct alleles (922 pooled) | nonsynonymous plus synonymous alleles for the gene with all 922 isolates analysed as one group, so an allele carried in both cohorts is counted once. |
| Δlog<sub>2</sub>(pN/pS) | log2 pN/pS of the first group minus that of the second |
| Δlog<sub>2</sub>(pN/pS) rank | genome-wide rank by that difference, 1 = largest |
| χ<sup>2</sup> P-value | P-value of that statistic at 1 degree of freedom |
| χ<sup>2</sup> rank | genome-wide rank by χ<sup>2</sup>, 1 = largest |

**Datafile S5.** Other positive selection results from *M. tuberculosis* selection screens of clinical isolates.

| **Column** | **Description** |
|---|---|
| Gene ID | H37Rv locus tag, e.g. Rv0290 |
| Gene name | gene symbol where one exists, otherwise '-' |
| Function / annotation | H37Rv functional annotation |
| DPD > 0.95 | yes if DPD > 0.95 |
| Culviner 2025 Table S1 pN/pS>1 | yes if Culviner et al. 2025 Supplemental Table S1 All Strains pN/pS is greater than 1 |
| Ioerger & Shatby 2025 Window 95% CI LB>1 | yes if the Window-model 95% CI lower bound on ω is greater than 1 |
| Deng 2024 Table 1 | yes if the gene is one of the 47 on Deng et al. 2024 main Table 1 |
| Farhat 2013 Table S2 | yes if the gene is on Farhat et al. 2013 Supplementary Table 2 (143 genes) |

